# inferRecom: Detection of meiotic recombination in nuclear families

**DOI:** 10.64898/2026.12.29.775746

**Authors:** Catherine F. Mahoney, Michael Salter-Townshend, Denis C. Shields

## Abstract

**Summary:** The R/Bioconductor package inferRecom detects recombination analytically in nuclear families with two parents and two or more children, applies a genetic distance and/or SNP-based filter to remove artifacts inconsistent with homologous recombination due to interference, detects runs of homozygosity, implements chromosome-scale phasing at informative markers, and integrates with genomic visualization tools such as the UCSC Genome Browser.

## Introduction

Accurate detection of recombination events is essential for haplotype inference, investigating disease associations with *de novo* recombination, understanding fluctuations in recombination rates, and other applications. Recombination can be inferred straightforwardly from phased haplotypes, but most methods for inferring recombination through phasing are computationally expensive and may require population reference panels or long-read sequencing data. While some population-based phasing methods achieve high accuracy over short distances, switch error rates (arising from genotyping error and small gene conversions that are not associated with the long range recombination of large chromosomal regions) accumulate over long genetic distances, limiting the utility of these methods for chromosome-scale recombination inference.

We have developed an R package, inferRecom, to carry out recombination inference for nuclear families, providing a lightweight, Bioconductor-integrated interface for users to investigate likely recombination events (Mahoney CF, Salter-Townshend, and Shields 2026). The package uses a compact analytical model to determine where siblings switch from sharing the same parental haplotype to inheriting the opposite (Chowdhury *et al*. 2009). Because it does not rely on a Hidden Markov Model (HMM) like many existing phasing softwares such as MERLIN, inferRecom runs rapidly on a standard computer (Abecasis *et al*. 2002). It also works directly on nuclear family data, without needing a reference panel or large sample of unrelated individuals, as required by Beagle or a SHAPEIT/DuoHMM pipeline (O’Connell *et al*. 2014, Browning *et al*. 2021). Finally, by requiring only unphased single nucleotide polymorphism (SNP) data for nuclear families, inferRecom allows for recombination inference in families in standard genome-wide association study (GWAS) type datasets without the need for long-read sequencing (Xu *et al*. 2020). Here, we present the inferRecom Bioconductor compatible software to infer recombination events in nuclear families and demonstrate its functionality in real and simulated nuclear family data from CEPH and the Platinum Pedigree Consortium (Dausset *et al*. 1990, Kronenberg *et al*. 2025).

## Materials and Methods

inferRecom detects recombination by identifying transitions in parental haplotype transmission patterns across informative SNP markers in autosomes as described in previous work applied to GWAS (Coop *et al*. 2008, Chowdhury *et al*. 2009). Briefly, the method for detecting homologous recombination compares child genotypes to each other at a subset of SNPs that are informative for recombination (Supplementary Figure 1). An informative SNP occurs where one parent is homozygous for the SNP and the other parent is heterozygous, indicating which alleles each child has inherited identical-by-descent. Where the inherited haplotype changes, each sibling is compared to a reference sibling, and the crossover is assigned to the smallest group. With only two siblings, the crossover can only be localized, but with three or more, the recombinant child can be inferred (Supplementary Figure 1). Given that recombination events are rare, it is very unlikely that two siblings will have a recombination occur in the same interval between informative SNPs (McPeek and Speed 1995, Jones and Franklin 2006, Chowdhury *et al*. 2009).

The detection software requires that (1) both parents are genotyped at the same set of markers; (2) there are at least two offspring per family; (3) SNP markers are biallelic in PLINK binary format (Purcell *et al*. 2007). The *xoDetect()* function processes unphased genotype data to identify putative recombination intervals bounded by informative homozygous/heterozygous parental markers. Two filtering criteria can be used to reduce false positives: (1) a minimum number of consecutive informative SNPs (default: 5 SNPs), and (2) a minimum genetic distance (default: 1 cM). The genetic distance filter is particularly important for eliminating closely-spaced events inconsistent with crossover interference. Results are returned as GenomicRanges objects (Lawrence *et al*. 2013) indicating the flanking SNP identifiers and locations, allowing integration with Bioconductor workflows (Gentleman *et al*. 2004, Huber *et al*. 2015) and supporting export to BED format for UCSC genome browser visualization.

The function *hzRun()* detects homozygous segments using customizable thresholds for physical length (default: 1 Mb), marker count (default: 5 SNPs), or genetic distance. Long homozygous runs reduce informative marker density and affect recombination interval resolution. Furthermore, runs of homozygosity themselves are informative in population genetics and are associated with autism spectrum disorder and other neurodevelopmental disorders (Gamsiz *et al*. 2013, Adi *et al*. 2015, Oddsson *et al*. 2023).

The function *xoPhase()* produces long-range haplotype phase at informative markers by leveraging identity-by-descent segments between recombination events. Unlike population-based methods that accumulate switch errors over long distances, this approach provides accurate phase information spanning entire chromosomes. Additional details of the phasing algorithm are provided in Supplementary Method 1. Phase is inferred for all family members in nuclear families with ≥3 children and output as a VCF file (Danecek *et al*. 2011).

Integration with Bioconductor visualization packages such as Gviz and trackViewer enables R-based plotting of recombination intervals at the local and chromosome levels (Figure 1) (Hahne and Ivanek 2016, Ou and Zhu 2019). The package also exports BED-format tracks of both recombination intervals and runs of homozygosity for the UCSC Genome Browser, facilitating comparison with population recombination rate maps, gene annotations, and disease-associated loci (Supplementary Figure 3).

**Figure 1:**
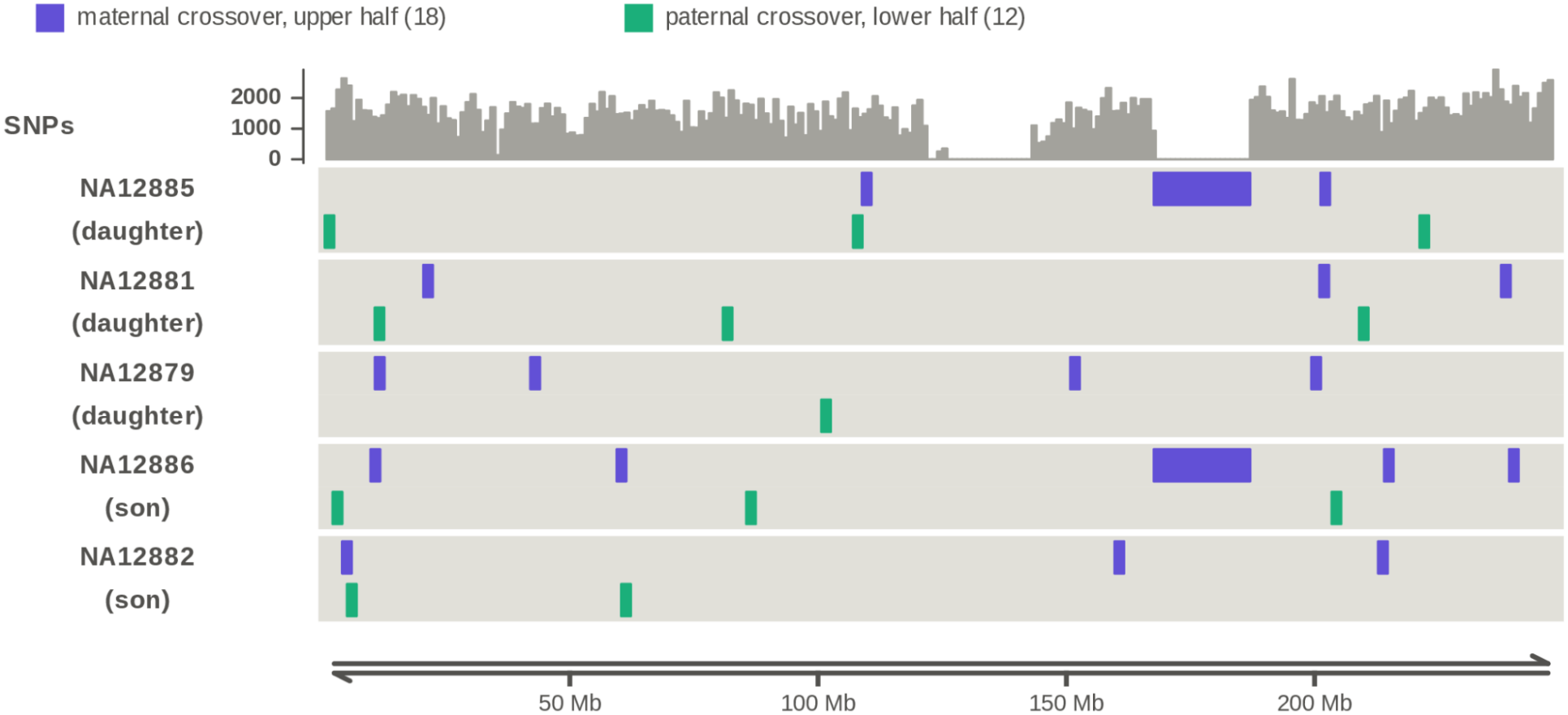
Distribution of maternal and paternal recombination intervals detected in the Platinum Pedigree Consortium in chromosome 1 and visualized using the Bioconductor Gviz package. In regions of high SNP density, recombinations can be resolved to short intervals, while regions with few or no SNPs will have wider intervals. Alt text: Maternal and paternal recombination intervals are plotted along chromosome 1 for each of five children. Above the intervals, SNP density is displayed, showing that two wide intervals span a low-SNP-density region.

The package includes a vignette with nuclear families simulated from the same pedigree used in the Results (Dimitromanolakis *et al*. 2019). Eight families were generated using 1,162 SNPs on chromosome 4 using a uniform map of 100 cM to increase density for demonstration.

## Results and Discussion

Testing in real biological data was carried out using genotype data from the Platinum Pedigree Consortium (PPC). The Consortium has published a public “truth set” of two parents and five children from a single nuclear family in the large four-generation pedigree of central European ancestry residing in Utah (Kronenberg *et al*. 2025). Code to reproduce the PPC pipeline is available at the repository in the availability statement (Mahoney, Salter-Townshend, and Shields 2026). Functions were tested here serially on a single thread to benchmark performance of a standard laptop using memory under 2 GB. Over 22 autosomes, *xoDetect()* took 215 s, *hzRun()* took 29 s, and *xoPhase()* took 574 s.

The total recombinations per paternal and maternal meiosis aligned closely with expectation from the population recombination maps (Bhérer, Campbell, and Auton 2017). There was an average of 39.00 crossovers per maternal meiosis, compared with 40.94 crossovers expected from the map, and 28.80 crossovers per paternal meiosis, compared with 26.08 crossovers expected. Distributions of crossovers are shown in Supplementary Figures 2.1-2.22. In each case, the number of crossovers observed in each child was within a biologically plausible range and matched exactly to the number of recombination events (195 maternal, 144 paternal) and overlapped the location identified by the PPC (Supplementary Table 1) (Krätschmer *et al*. 2026). The median interval width was approximately 19 kb. There was a small number of very wide intervals in sparse SNP regions (Supplementary Figures 3,4 and Supplementary Table 2). Removing intervals greater than 1 MB, the mean (SD) width was 34 kb (54 kb) compared to 290 kb (1,880 kb) when all intervals were included. Three short runs of homozygosity were detected with 100 or more SNPs and physical distance greater than 1 Mb (Supplementary Table 3). Two runs occurred in SNP-sparse regions, while the third was 1,535 SNPs and 1.06 Mb (0.40 cM) in length, still well below the 4 Mb that can occur commonly in outbred European families (McQuillan *et al*. 2008). We compared the haplotypes inferred by *xoPhase()* to PPC haplotypes derived by Mendelian inheritance for the entire 4-generation pedigree. More than 99% of SNPs could be phased, including the vast majority of loci where both parents were heterozygous (Supplementary Table 4, Supplementary Figure 5). At every genotype that could be phased, the *xoPhase()* result matched the phase from the PPC phased genotypes.

inferRecom enables efficient, chromosome-scale analysis of recombination and haplotype phase. Limitations of the method as a whole include the requirement for complete nuclear family structures with multiple children, which limits applicability to case-parent trios or population isolates, and dependence on genetic maps, whose availability can be limited for many populations and species.

## Conclusion

inferRecom enables investigation of recombination’s role in disease by providing accurate, high-resolution recombination data. Applications include testing for recombination rate differences between cases and controls, identifying recombination hotspots enriched for disease-associated variants, and constructing chromosome-scale haplotypes for rare variant analysis within the Bioconductor ecosystem.

## Acknowledgements and Funding

This work was supported by Taighde Éireann - Research Ireland [grant number 2019/EPSPG/443 in partnership with Genuity Science; grant number 23/RC/13506 at Rinn Artificial Intelligence to MST].

The authors declare no conflict of interest.

*inferRecom* was developed with assistance from Claude Opus 5.5 (Anthropic).

