## Supplementary Materials for "inferRecom: Detection of meiotic recombination in nuclear families"


Catherine F. Mahoney[1,2], Michael Salter-Townshend[3], Denis C. Shields[1,2*]

1 Conway Institute of Biomolecular and Biomedical Research, University College Dublin, Dublin, Ireland D04 V1W8

2 School of Medicine, University College Dublin, Dublin, Ireland D04 V1W8

3 School of Mathematics and Statistics, University College Dublin, Dublin, Ireland D04 V1W8


*Data availability statement*: inferRecom is available on Bioconductor 3.24 under a GPL license. Supporting code for this application note is available at https://github.com/catherinefayemahoney/inferRecom-platinum-pedigree (https://doi.org/10.5281/zenodo.25477292). Platinum Pedigree Consortium data are available from https://github.com/Platinum-Pedigree-Consortium.


*Corresponding author: denis.shields@ucd.ie


This supplement contains Supplementary Figures 1-5, Supplementary Tables 1-4, and Supplementary Algorithm 1.

**Supplementary Figure 1:** Illustration of recombination inference method in families with three or more children

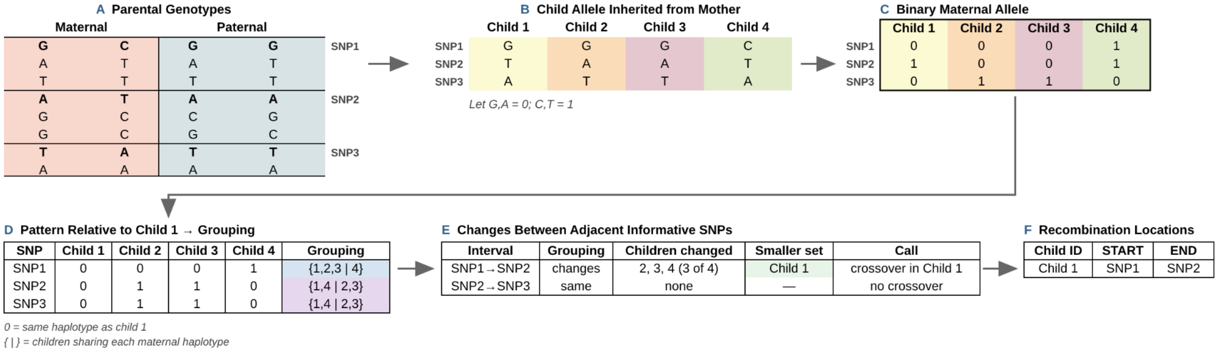

**A Parental Genotypes**

| Maternal | | Paternal | | |
|---|---|---|---|---|
| **G** | **C** | **G** | **G** | **SNP1** |
| A | T | A | T | |
| T | T | T | T | |
| **A** | **T** | **A** | **A** | **SNP2** |
| G | C | C | G | |
| G | C | G | C | |
| **T** | **A** | **T** | **T** | **SNP3** |
| A | A | A | A | |

**B Child Allele Inherited from Mother**

| | Child 1 | Child 2 | Child 3 | Child 4 |
|---|---|---|---|---|
| **SNP1** | G | G | G | C |
| **SNP2** | T | A | A | T |
| **SNP3** | A | T | T | A |

*Let G,A = 0; C,T = 1*

**C Binary Maternal Allele**

| | Child 1 | Child 2 | Child 3 | Child 4 |
|---|---|---|---|---|
| **SNP1** | 0 | 0 | 0 | 1 |
| **SNP2** | 1 | 0 | 0 | 1 |
| **SNP3** | 0 | 1 | 1 | 0 |

**D Pattern Relative to Child 1 → Grouping**

| SNP | Child 1 | Child 2 | Child 3 | Child 4 | Grouping |
|---|---|---|---|---|---|
| SNP1 | 0 | 0 | 0 | 1 | {1,2,3 \| 4} |
| SNP2 | 0 | 1 | 1 | 0 | {1,4 \| 2,3} |
| SNP3 | 0 | 1 | 1 | 0 | {1,4 \| 2,3} |

*0 = same haplotype as child 1*
*{ | } = children sharing each maternal haplotype*

**E Changes Between Adjacent Informative SNPs**

| Interval | Grouping | Children changed | Smaller set | Call |
|---|---|---|---|---|
| SNP1→SNP2 | changes | 2, 3, 4 (3 of 4) | Child 1 | crossover in Child 1 |
| SNP2→SNP3 | same | none | — | no crossover |

**F Recombination Locations**

| Child ID | START | END |
|---|---|---|
| Child 1 | SNP1 | SNP2 |

### Supplementary Figures 2.1-2.22: Distribution of Recombinations by Individual and Chromosome

Recombinations in each chromosome are presented on Gviz plots. Most recombinations can be resolved to within a short interval, while intervals in SNP-sparse regions are wider. It is apparent in several plots that no recombinations have been detected in a child for a given parent. Notably, no paternal recombinations were detected for any child on paternal chr21. It is possible that all five children had a recombination in the very SNP-sparse p-arm and thus the recombinations were not detected. This result is consistent with the Platinum Pedigree recombination results, where no paternal chr21 recombinations were detected either.

**Supplementary Figure 2.1. Crossover intervals detected by xoDetect() on chr1, CEPH-1463 family A**

Platinum Pedigree truthset, GRCh38, 335,533 SNPs (top track: SNPs per Mb). Each bar spans the two SNPs flanking a crossover (drawn at least 3 pixels wide).

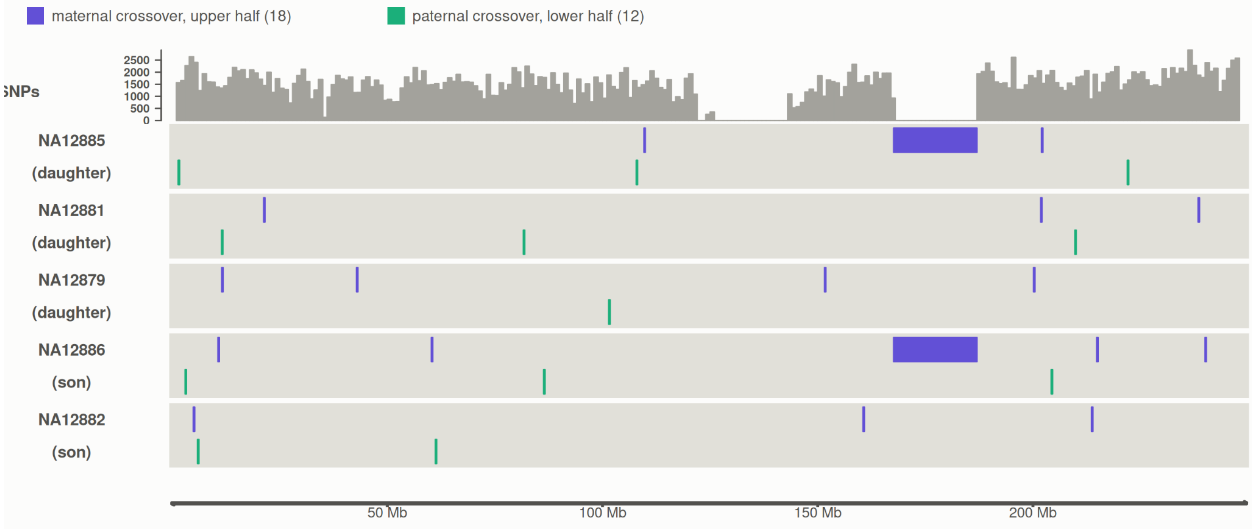


**Supplementary Figure 2.2. Crossover intervals detected by xoDetect() on chr2, CEPH-1463 family A**

Platinum Pedigree truthset, GRCh38, 382,314 SNPs (top track: SNPs per Mb). Each bar spans the two SNPs flanking a crossover (drawn at least 3 pixels wide).

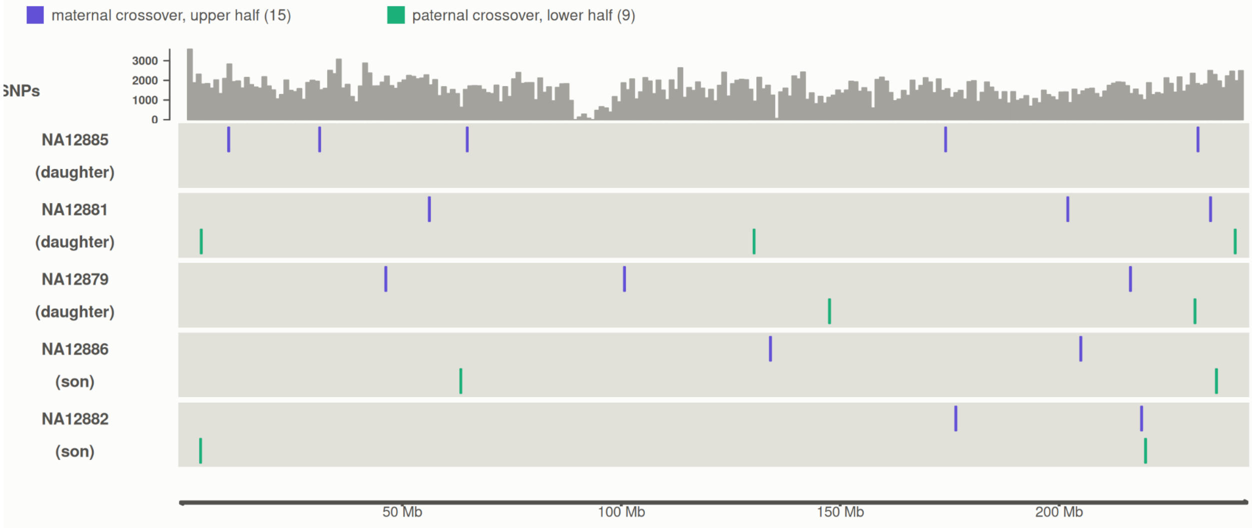

**Supplementary Figure 2.3. Crossover intervals detected by xoDetect() on chr3, CEPH-1463 family A**

Platinum Pedigree truthset, GRCh38, 330,901 SNPs (top track: SNPs per Mb). Each bar spans the two SNPs flanking a crossover (drawn at least 3 pixels wide).

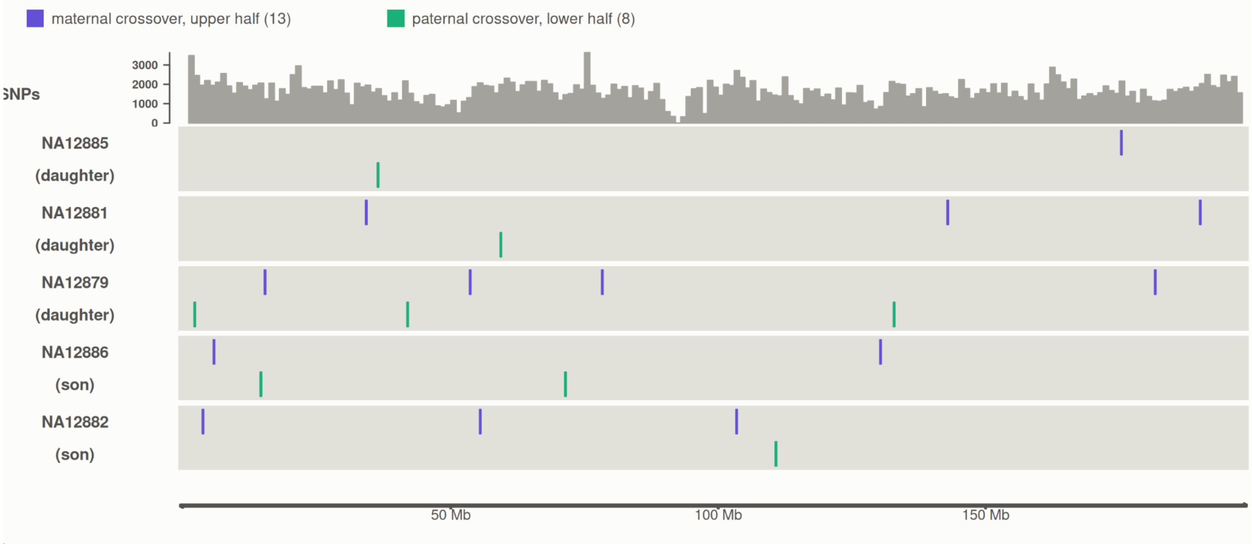


**Supplementary Figure 2.4. Crossover intervals detected by xoDetect() on chr4, CEPH-1463 family A**

Platinum Pedigree truthset, GRCh38, 339,680 SNPs (top track: SNPs per Mb). Each bar spans the two SNPs flanking a crossover (drawn at least 3 pixels wide).

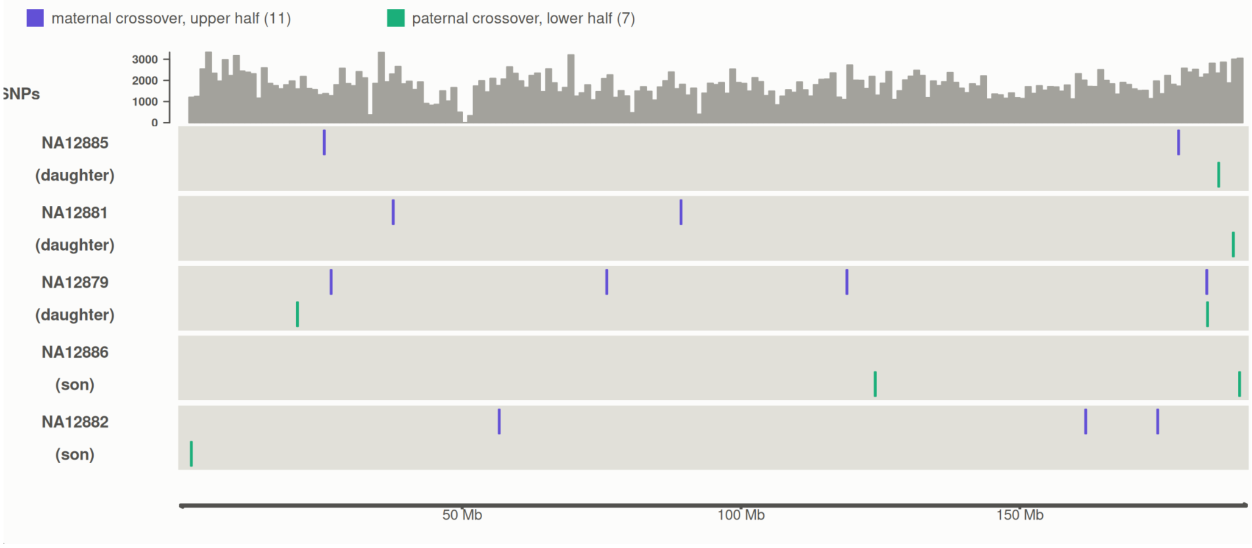

**Supplementary Figure 2.5. Crossover intervals detected by xoDetect() on chr5, CEPH-1463 family A**

Platinum Pedigree truthset, GRCh38, 303,545 SNPs (top track: SNPs per Mb). Each bar spans the two SNPs flanking a crossover (drawn at least 3 pixels wide).

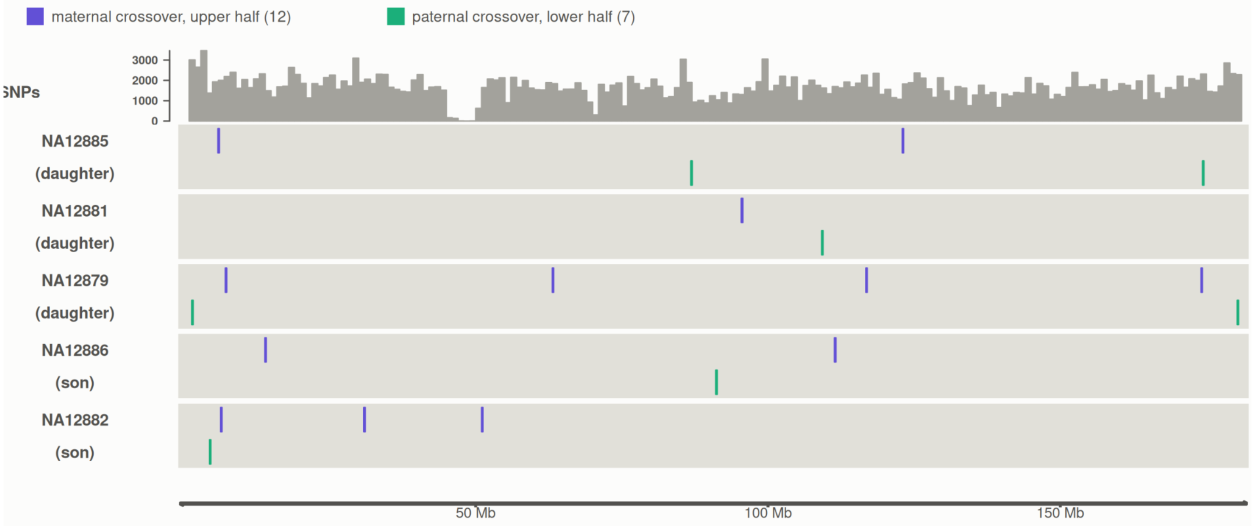


**Supplementary Figure 2.6. Crossover intervals detected by xoDetect() on chr6, CEPH-1463 family A**

Platinum Pedigree truthset, GRCh38, 322,685 SNPs (top track: SNPs per Mb). Each bar spans the two SNPs flanking a crossover (drawn at least 3 pixels wide).

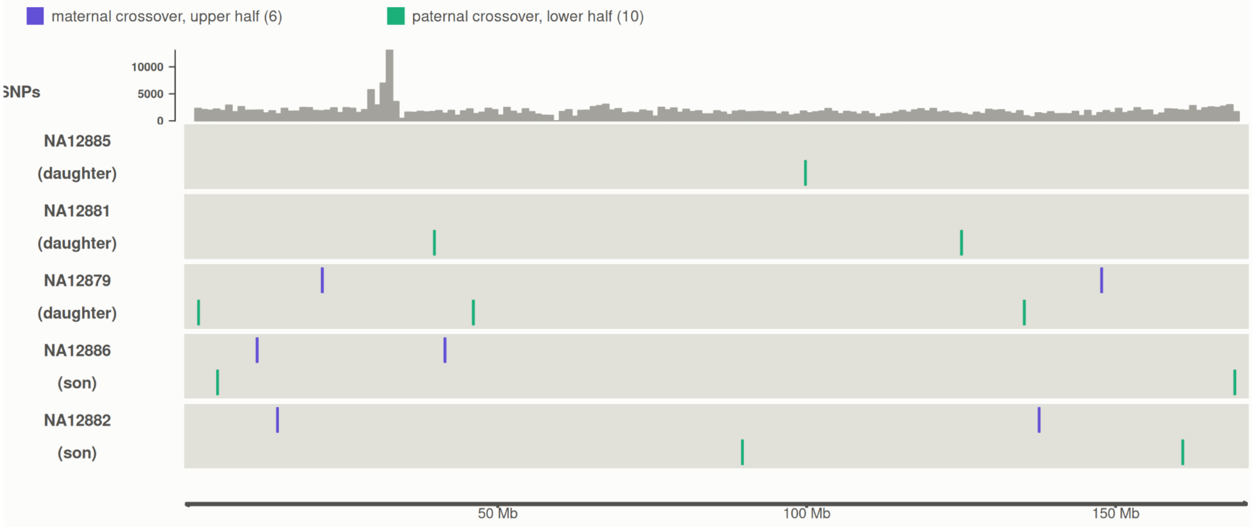

**Supplementary Figure 2.7. Crossover intervals detected by xoDetect() on chr7, CEPH-1463 family A**

Platinum Pedigree truthset, GRCh38, 284,712 SNPs (top track: SNPs per Mb). Each bar spans the two SNPs flanking a crossover (drawn at least 3 pixels wide).

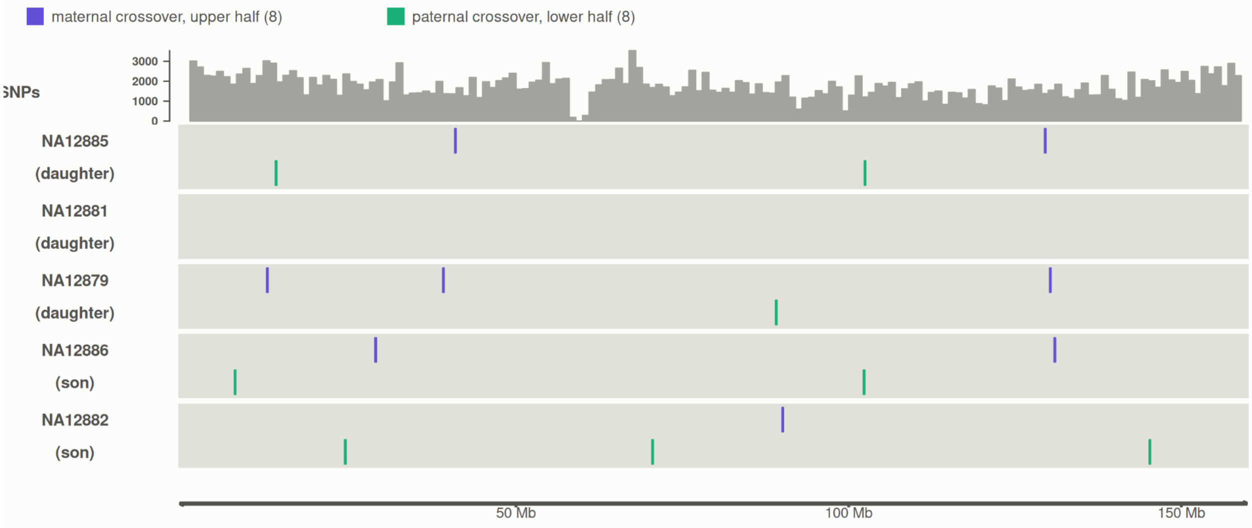


**Supplementary Figure 2.8. Crossover intervals detected by xoDetect() on chr8, CEPH-1463 family A**

Platinum Pedigree truthset, GRCh38, 251,802 SNPs (top track: SNPs per Mb). Each bar spans the two SNPs flanking a crossover (drawn at least 3 pixels wide).

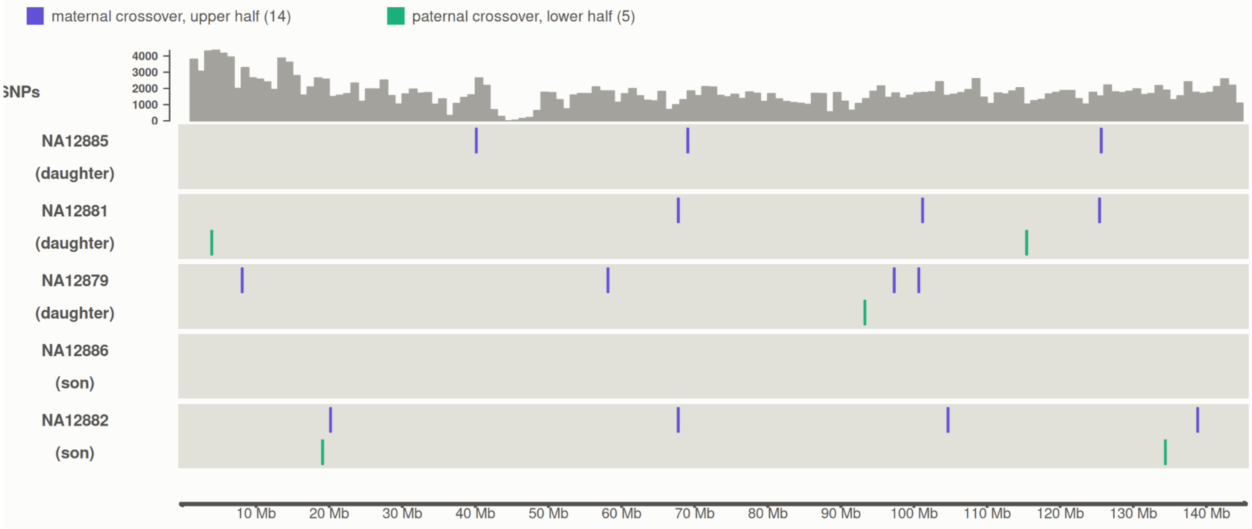

**Supplementary Figure 2.9. Crossover intervals detected by xoDetect() on chr9, CEPH-1463 family A**

Platinum Pedigree truthset, GRCh38, 190,029 SNPs (top track: SNPs per Mb). Each bar spans the two SNPs flanking a crossover (drawn at least 3 pixels wide).

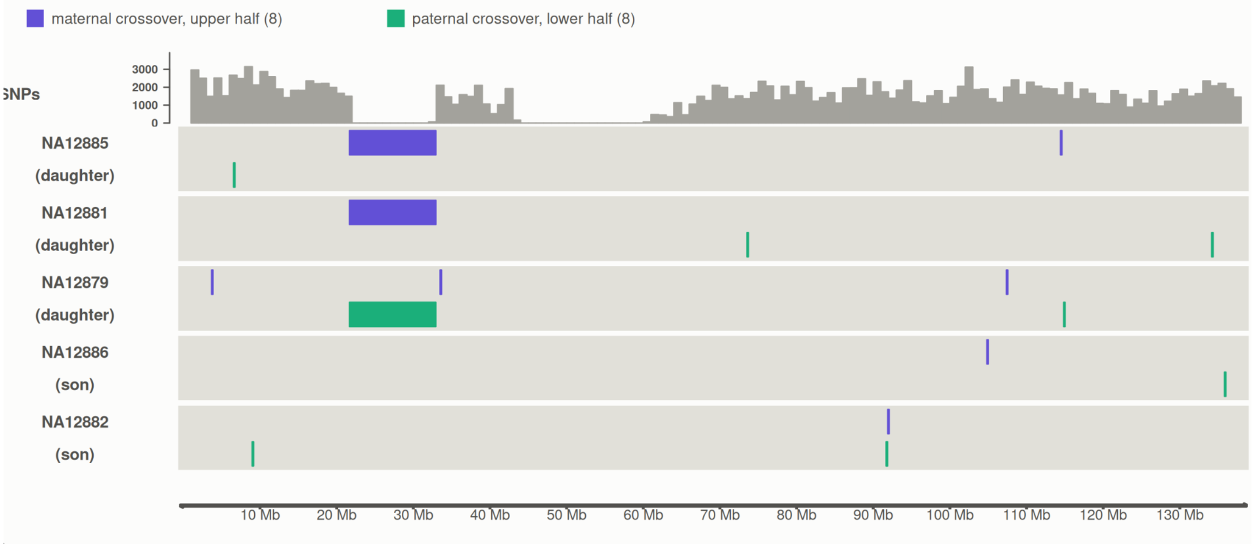


**Supplementary Figure 2.10. Crossover intervals detected by xoDetect() on chr10, CEPH-1463 family A**

Platinum Pedigree truthset, GRCh38, 244,273 SNPs (top track: SNPs per Mb). Each bar spans the two SNPs flanking a crossover (drawn at least 3 pixels wide).

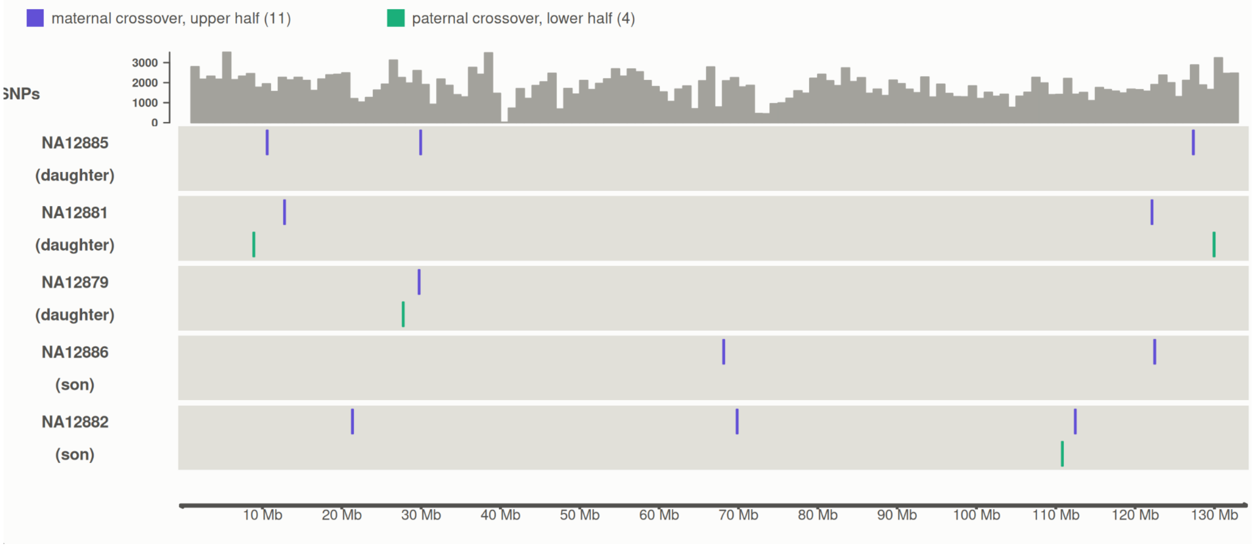

**Supplementary Figure 2.11. Crossover intervals detected by xoDetect() on chr11, CEPH-1463 family A**

Platinum Pedigree truthset, GRCh38, 234,495 SNPs (top track: SNPs per Mb). Each bar spans the two SNPs flanking a crossover (drawn at least 3 pixels wide).

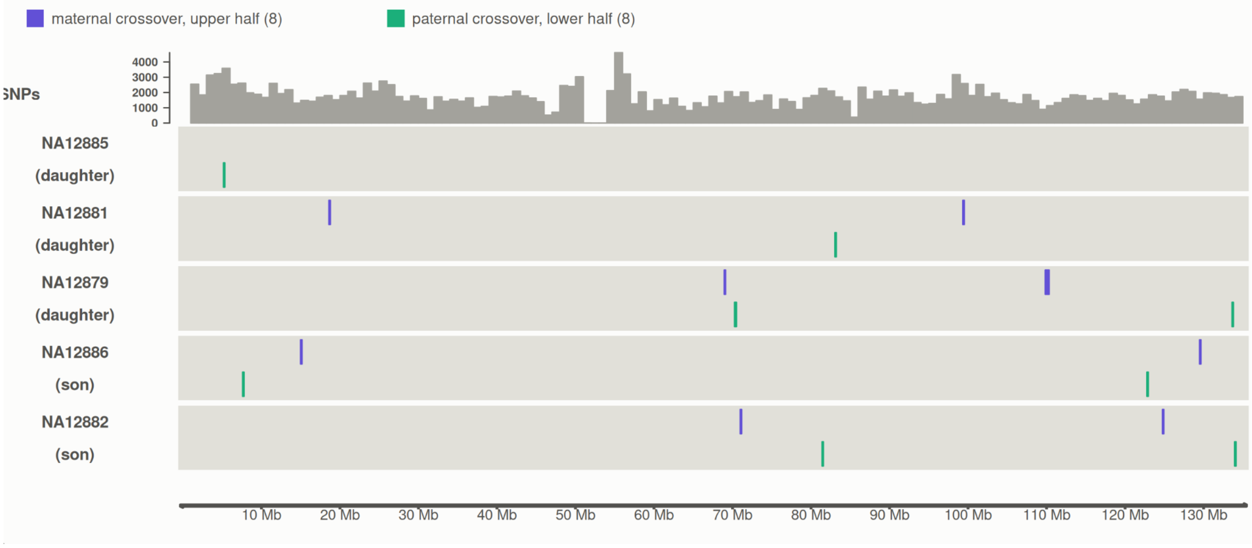


**Supplementary Figure 2.12. Crossover intervals detected by xoDetect() on chr12, CEPH-1463 family A**

Platinum Pedigree truthset, GRCh38, 232,335 SNPs (top track: SNPs per Mb). Each bar spans the two SNPs flanking a crossover (drawn at least 3 pixels wide).

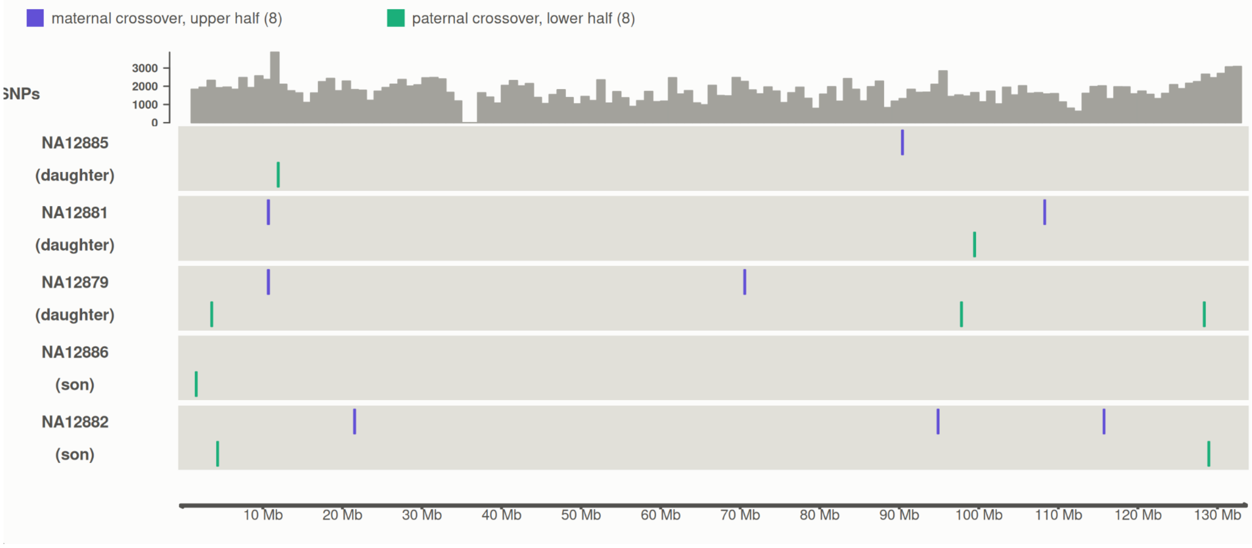

**Supplementary Figure 2.13. Crossover intervals detected by xoDetect() on chr13, CEPH-1463 family A**

Platinum Pedigree truthset, GRCh38, 160,947 SNPs (top track: SNPs per Mb). Each bar spans the two SNPs flanking a crossover (drawn at least 3 pixels wide).

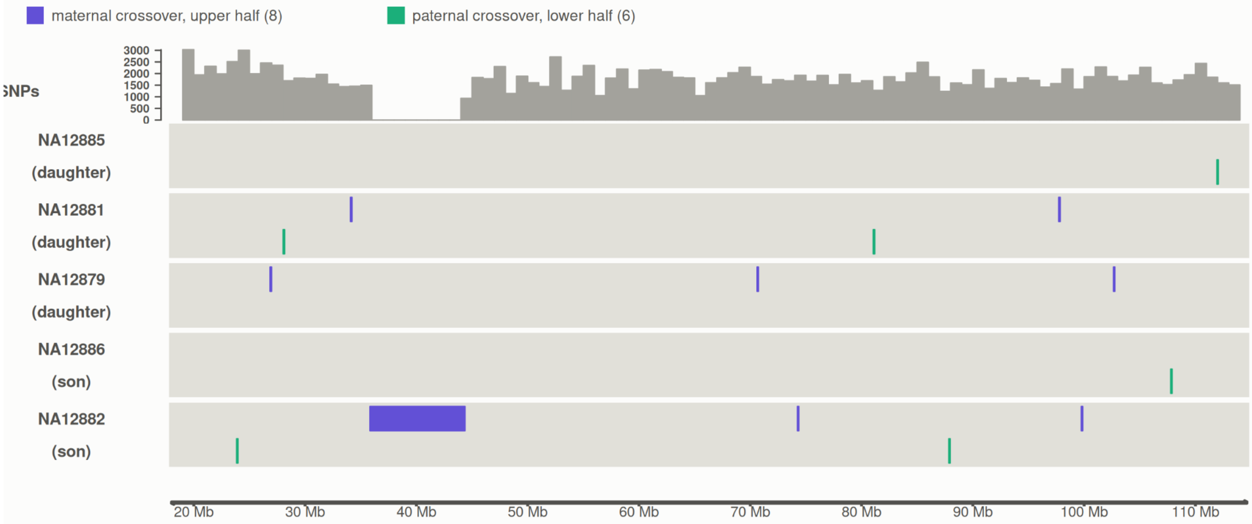



**Supplementary Figure 2.14. Crossover intervals detected by xoDetect() on chr14, CEPH-1463 family A**

Platinum Pedigree truthset, GRCh38, 145,480 SNPs (top track: SNPs per Mb). Each bar spans the two SNPs flanking a crossover (drawn at least 3 pixels wide).

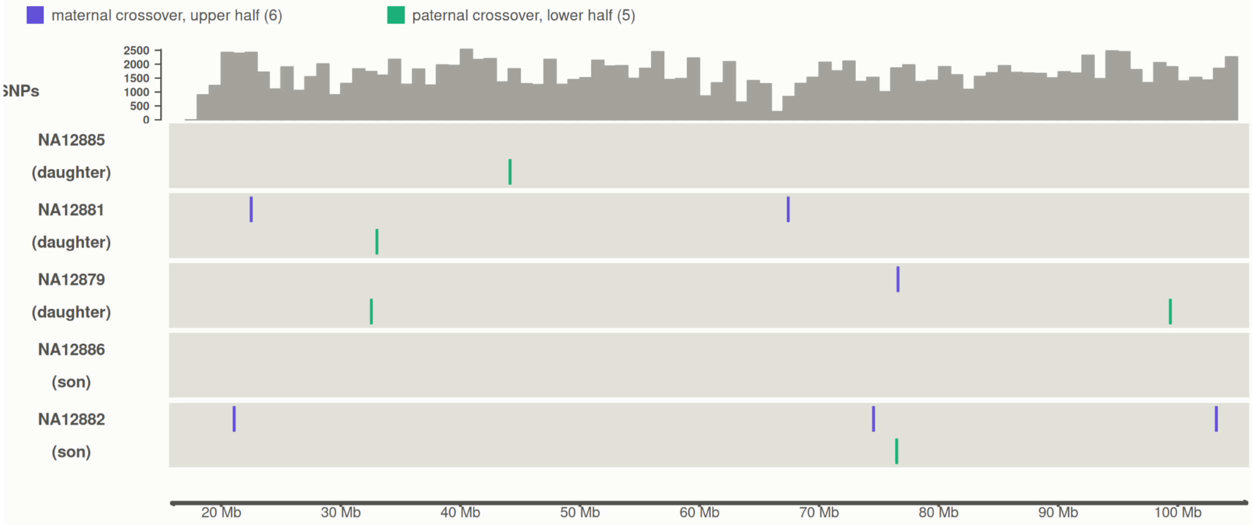

**Supplementary Figure 2.15. Crossover intervals detected by xoDetect() on chr15, CEPH-1463 family A**

Platinum Pedigree truthset, GRCh38, 141,151 SNPs (top track: SNPs per Mb). Each bar spans the two SNPs flanking a crossover (drawn at least 3 pixels wide).

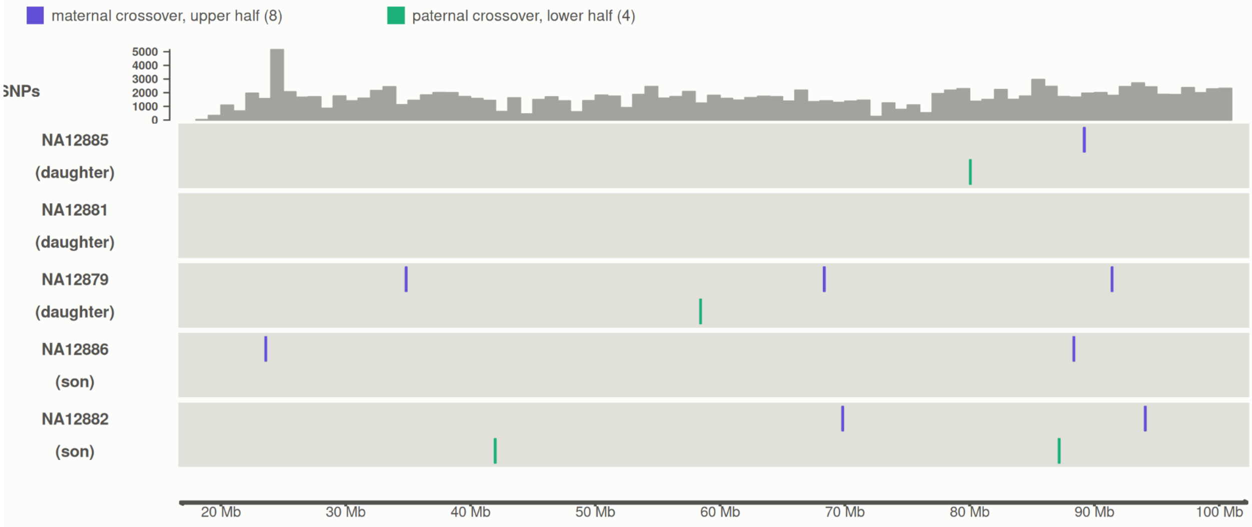



**Supplementary Figure 2.16. Crossover intervals detected by xoDetect() on chr16, CEPH-1463 family A**

Platinum Pedigree truthset, GRCh38, 145,067 SNPs (top track: SNPs per Mb). Each bar spans the two SNPs flanking a crossover (drawn at least 3 pixels wide).

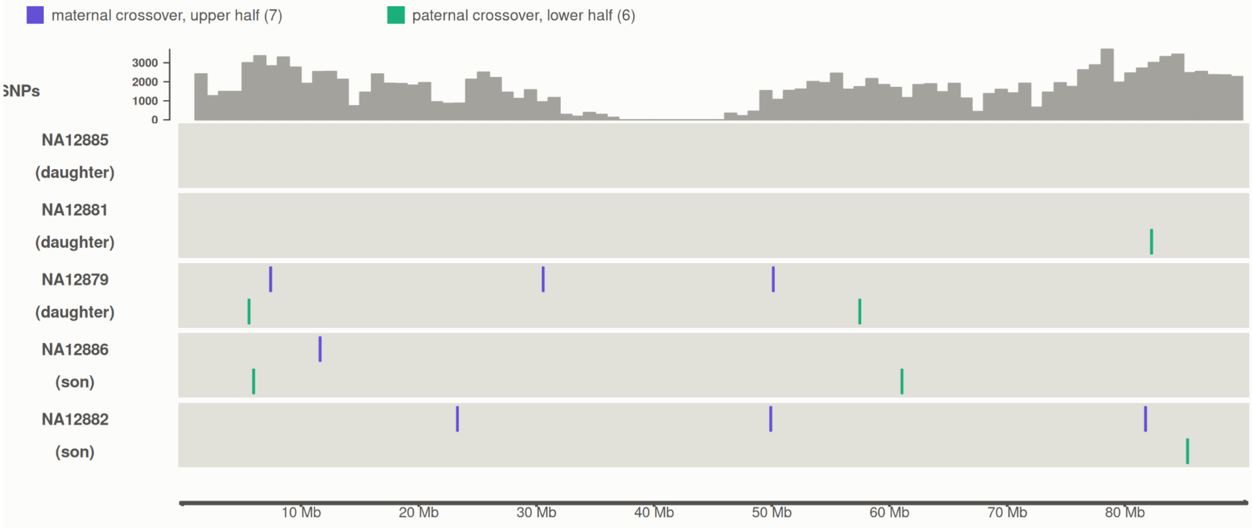

**Supplementary Figure 2.17. Crossover intervals detected by xoDetect() on chr17, CEPH-1463 family A**

Platinum Pedigree truthset, GRCh38, 136,460 SNPs (top track: SNPs per Mb). Each bar spans the two SNPs flanking a crossover (drawn at least 3 pixels wide).

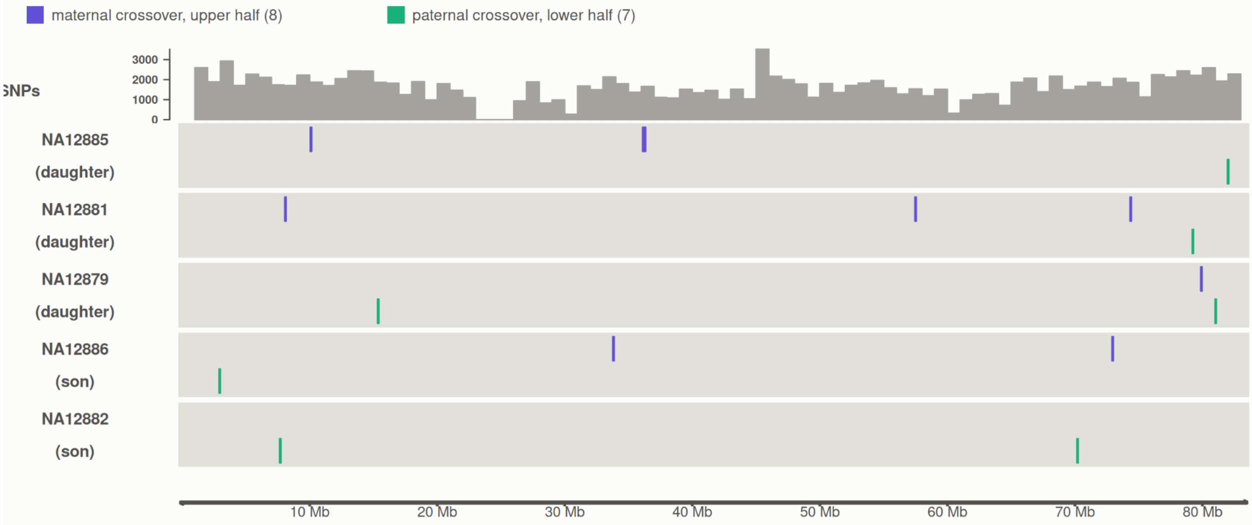



**Supplementary Figure 2.18. Crossover intervals detected by xoDetect() on chr18, CEPH-1463 family A**

Platinum Pedigree truthset, GRCh38, 127,423 SNPs (top track: SNPs per Mb). Each bar spans the two SNPs flanking a crossover (drawn at least 3 pixels wide).

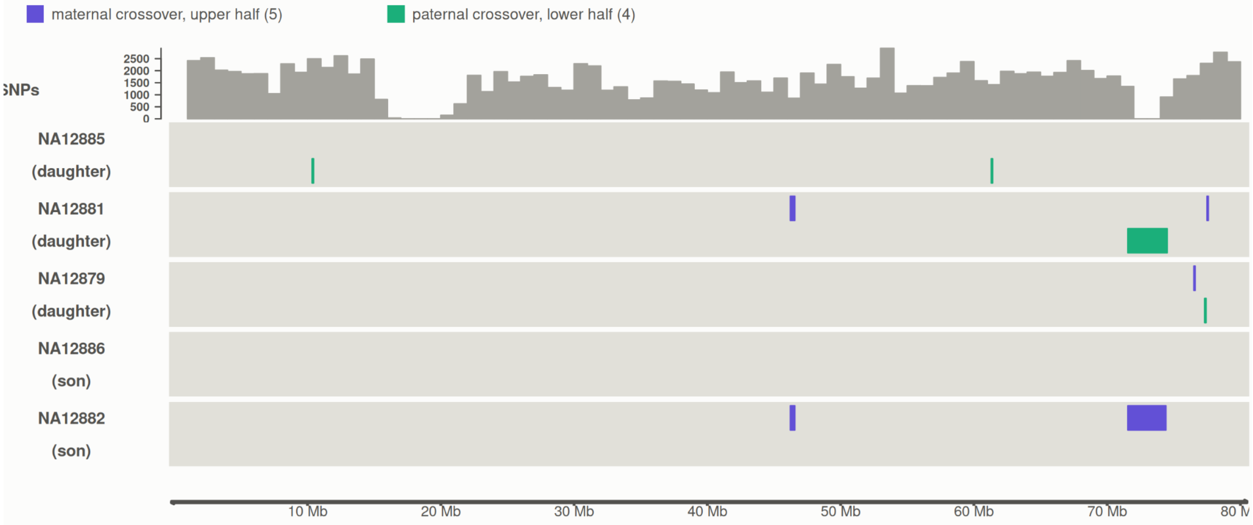

**Supplementary Figure 2.19. Crossover intervals detected by xoDetect() on chr19, CEPH-1463 family A**

Platinum Pedigree truthset, GRCh38, 114,997 SNPs (top track: SNPs per Mb). Each bar spans the two SNPs flanking a crossover (drawn at least 3 pixels wide).

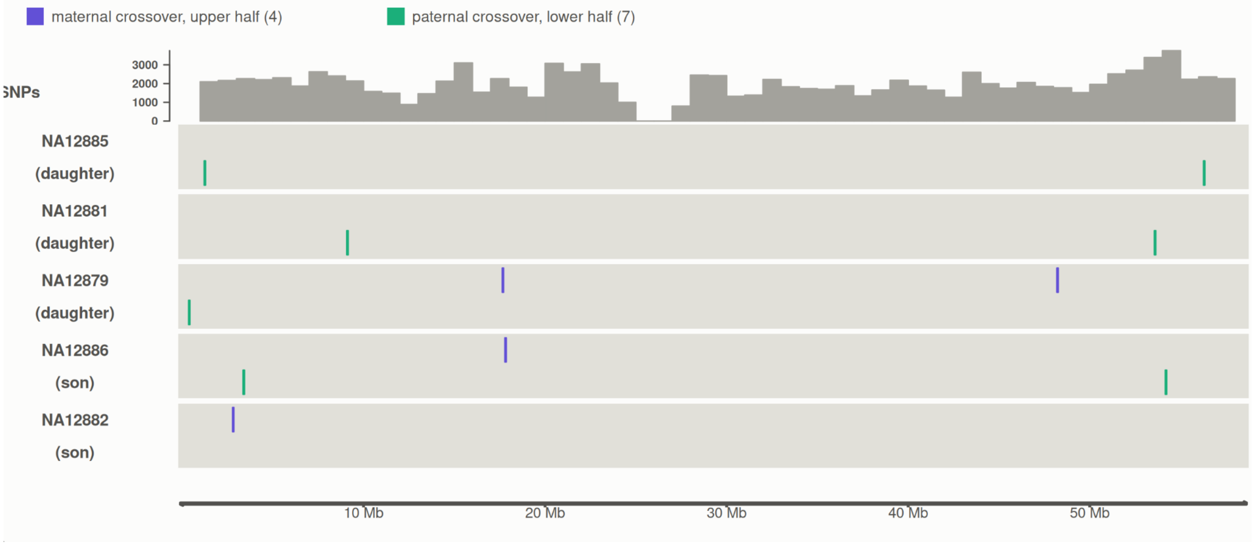



**Supplementary Figure 2.20. Crossover intervals detected by xoDetect() on chr20, CEPH-1463 family A**

Platinum Pedigree truthset, GRCh38, 108,334 SNPs (top track: SNPs per Mb). Each bar spans the two SNPs flanking a crossover (drawn at least 3 pixels wide).

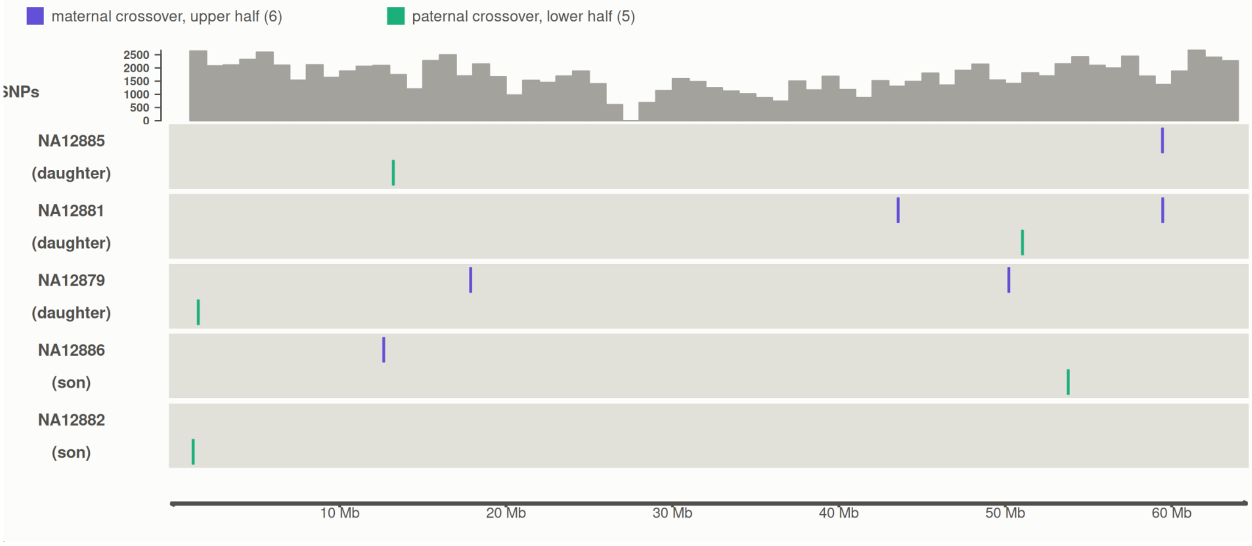

**Supplementary Figure 2.21. Crossover intervals detected by xoDetect() on chr21, CEPH-1463 family A**

Platinum Pedigree truthset, GRCh38, 66,130 SNPs (top track: SNPs per Mb). Each bar spans the two SNPs flanking a crossover (drawn at least 3 pixels wide).

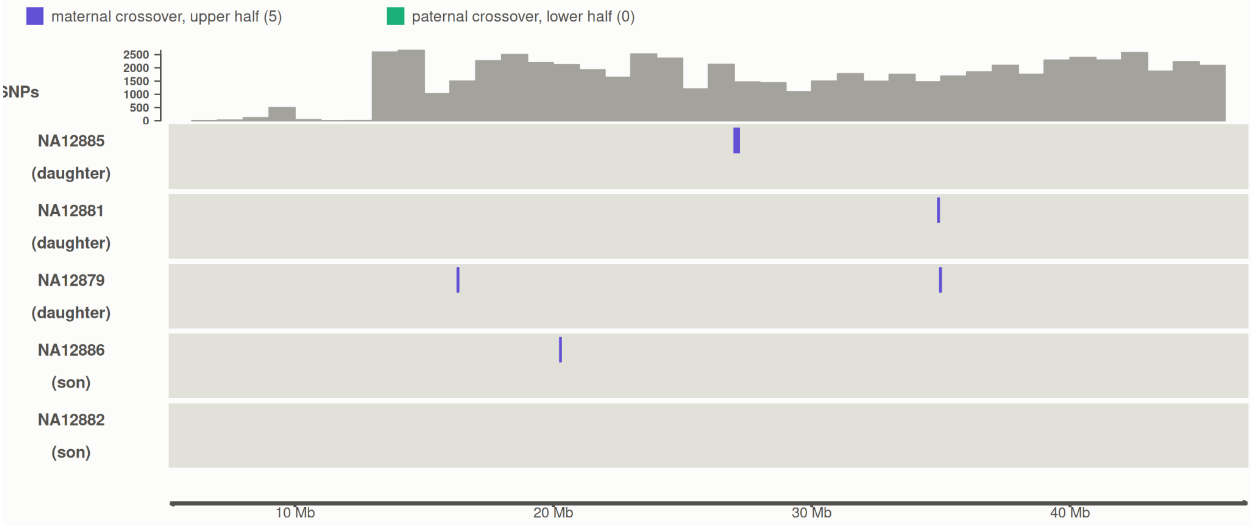



**Supplementary Figure 2.22. Crossover intervals detected by xoDetect() on chr22, CEPH-1463 family A**

Platinum Pedigree truthset, GRCh38, 67,949 SNPs (top track: SNPs per Mb). Each bar spans the two SNPs flanking a crossover (drawn at least 3 pixels wide).

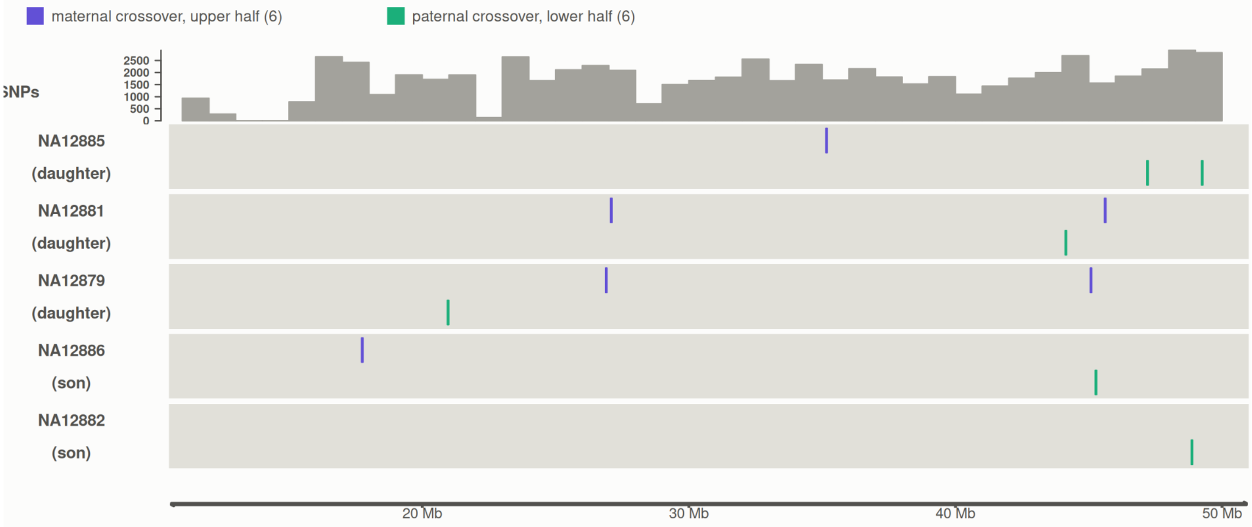

### Supplementary Figure 3: UCSC Genome Browser Visualization of Recombination Intervals

Intervals can easily be visualized in the UCSC Genome Browser. This image was generated using BED output that was then used as custom track input in the UCSC Genome Browser with additional gene and recombination rate map tracks.

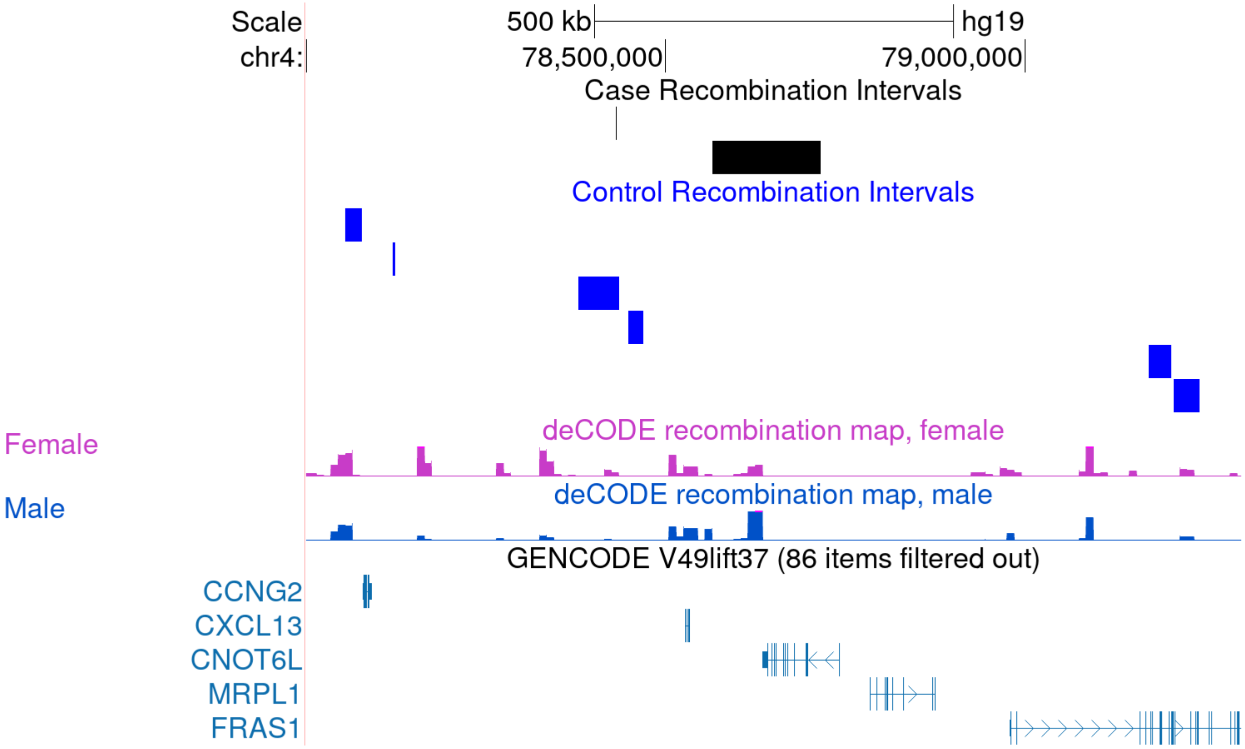

### Supplementary Figure 4: Width distribution of recombination intervals detected by *xoDetect()*

A small number of very wide intervals inflated the average interval width. The median width was 19 kb, and the mean width dropped from (mean (SD)) 290 kb (1,880 kb) to 34 kb (54 kb) when intervals over 1 MB were excluded.

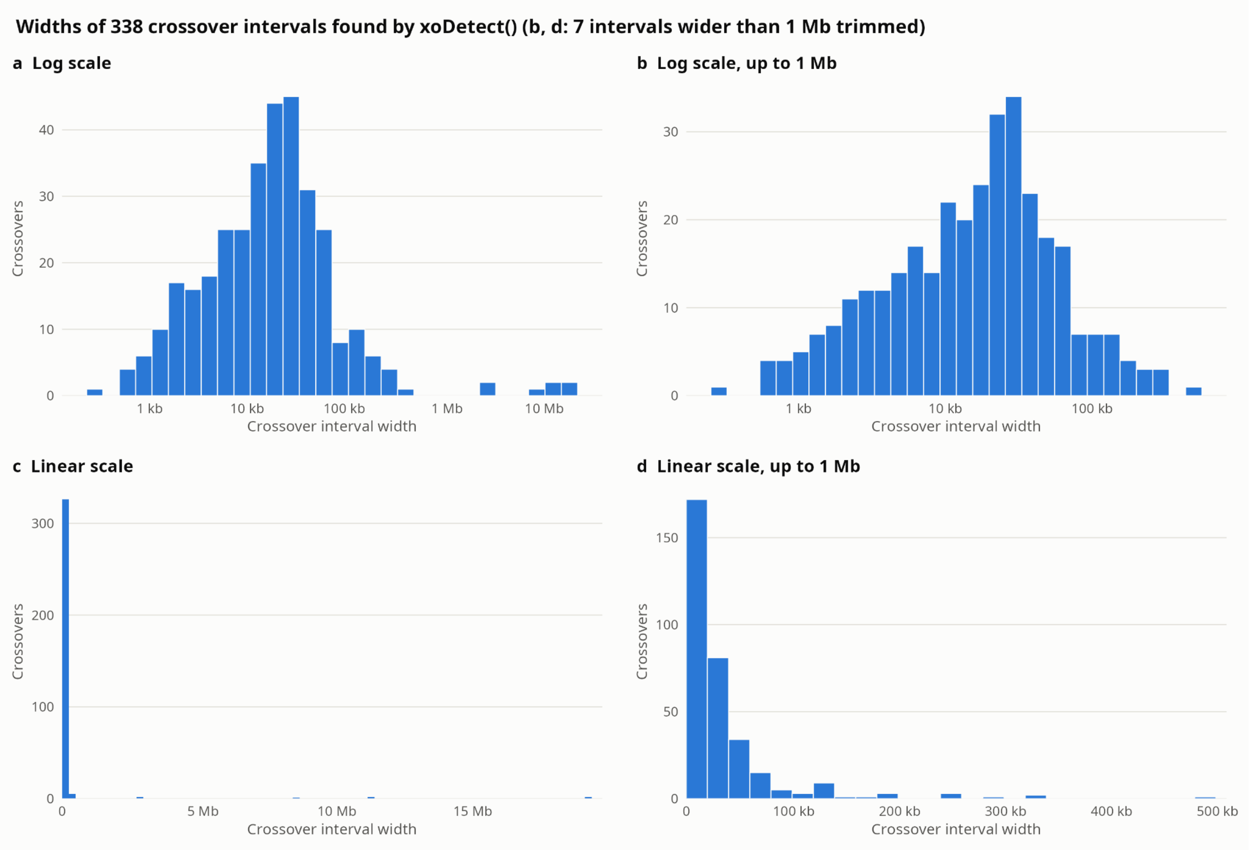

### Supplementary Figure 5: Phased regions, ambiguous segments, and crossovers

Phase-ambiguous segments comprised 3.9% of the genome. In these segments, all five children and both parents were heterozygous, and the haplotypes each child inherited from the mother placed them in the same state group as from the father, so these SNPs could not be phased. These segments contain 20,211 of the 20,312 total SNPs that could not be phased completely.

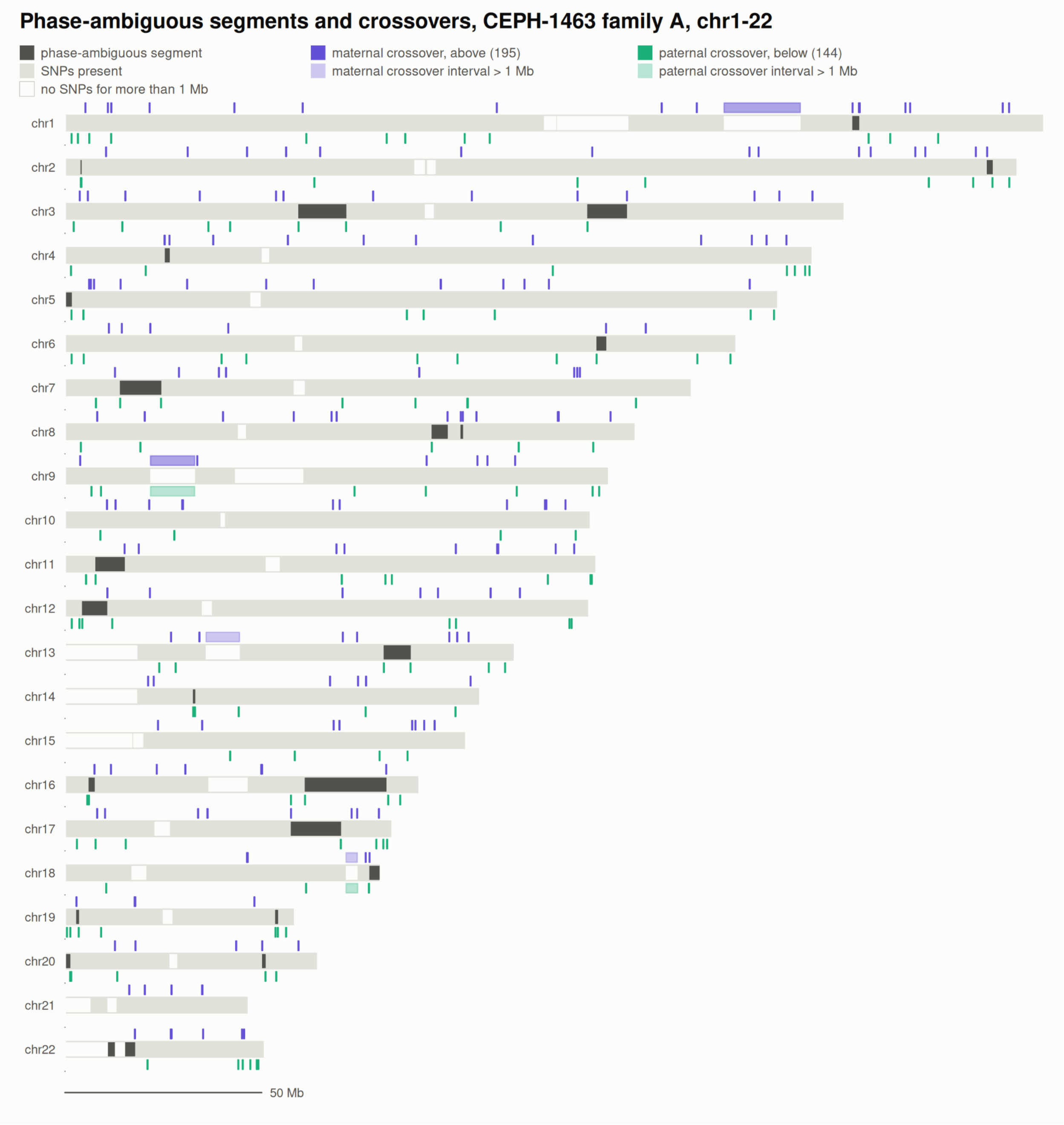

### Supplementary Table 1: Recombinations detected in the Platinum Pedigree Consortium truth set

The average total number of crossovers aligns closely to the expectation from population genetic maps. There is some variability in the total number of crossovers per child, though the values lie within a biologically plausible range.

| Individual | Role | Maternal | Paternal | Total |
| --- | --- | --- | --- | --- |
| NA12879 | Daughter | 56 | 34 | 90 |
| NA12881 | Daughter | 36 | 29 | 65 |
| NA12882 | Son | 44 | 31 | 75 |
| NA12885 | Daughter | 30 | 24 | 54 |
| NA12886 | Son | 29 | 26 | 55 |
| Mean per meiosis | | 39.0 | 28.8 | 67.8 |
| SD | | 11.2 | 4.0 | 15.1 |
| Expected per meiosis (map length / 100) | | 40.9 | 26.1 | 67.0 |
| Observed / expected | | 0.95 | 1.10 | 1.01 |

### Supplementary Table 2: Widths of recombination intervals detected by *xoDetect()*

Several very wide intervals inflated the mean width (see Supplementary Figure 4). When intervals wider than 1 Mb are removed, the mean width is approximately 34 kb compared to 290 kb when long intervals are retained.

| Intervals | Parent | N | Mean (kb) | SD (kb) | Median (kb) |
|---|---|---|---|---|---|
| All | Both | 339 | 289.8 | 1880.2 | 19.6 |
| All | Maternal | 195 | 410.5 | 2331.6 | 18.7 |
| All | Paternal | 144 | 126.4 | 966.2 | 22.2 |
| Up to 1 Mb | Both | 331 | 34.3 | 54.1 | 19 |
| Up to 1 Mb | Maternal | 189 | 38.9 | 65.4 | 16.2 |
| Up to 1 Mb | Paternal | 142 | 28.1 | 32.9 | 21.9 |

### Supplementary Table 3: Runs of homozygosity detected with *hzRun()*

Three runs of homozygosity met the 100-SNP and 1 Mb specified criteria in the pipeline. Two were in SNP-poor regions, while the third (chr1) was relatively larger with over 1,000 SNPs and 0.4 cM genetic distance. While relatively large compared to the others, the chr1 interval is still well within the 4 Mb length considered normal in outbred individuals of European ancestry.

| Chromosome | Start | End | Length (Mb) | Individual | SNPs | SNPs per Mb | Length (cM) |
| --- | --- | --- | --- | --- | --- | --- | --- |
| chr1 | 226991261 | 228049951 | 1.06 | NA12879 | 1535 | 1449.9 | 0.4 |
| chr6 | 58452807 | 60256359 | 1.8 | NA12886 | 128 | 71 | 0.02 |
| chr7 | 57943470 | 60916255 | 2.97 | NA12878 | 321 | 108 | 0 |

### Supplementary Table 4: Phasing coverage

In this large nuclear family with five children, over 99% of SNPs could be phased, including a large majority of SNPs where both parents were heterozygous. Families with fewer children and datasets which have more Mendel errors than the Platinum Pedigree Consortium data will have lower coverage. The phased genotypes agreed with the Platinum Pedigree Consortium phasing in all loci where phase could be inferred using *xoPhase().*

| Chr | SNPs | Phased | Partly Phased | Unphased | Fraction Phased | Both Parents Het | Unphased Both Parents Het |
|---|---|---|---|---|---|---|---|
| chr1 | 335,533 | 335,279 | 0 | 254 | 0.999 | 58,320 | 254 |
| chr2 | 382,314 | 381,905 | 1 | 408 | 0.999 | 67,226 | 408 |
| chr3 | 330,901 | 327,604 | 2 | 3,295 | 0.990 | 61,933 | 3,295 |
| chr4 | 339,680 | 339,565 | 3 | 112 | 1.000 | 67,626 | 112 |
| chr5 | 303,545 | 303,389 | 0 | 156 | 0.999 | 61,050 | 156 |
| chr6 | 322,685 | 322,399 | 0 | 286 | 0.999 | 57,338 | 286 |
| chr7 | 284,712 | 282,522 | 10 | 2,180 | 0.992 | 51,950 | 2,180 |
| chr8 | 251,802 | 250,841 | 0 | 961 | 0.996 | 50,736 | 961 |
| chr9 | 190,029 | 190,029 | 0 | 0 | 1.000 | 35,766 | 0 |
| chr10 | 244,273 | 244,273 | 0 | 0 | 1.000 | 41,767 | 0 |
| chr11 | 234,495 | 233,511 | 0 | 984 | 0.996 | 43,259 | 984 |
| chr12 | 232,335 | 231,150 | 0 | 1,185 | 0.995 | 44,422 | 1,185 |
| chr13 | 160,947 | 160,007 | 2 | 938 | 0.994 | 28,828 | 938 |
| chr14 | 145,480 | 145,396 | 0 | 84 | 0.999 | 28,685 | 84 |
| chr15 | 141,151 | 141,151 | 0 | 0 | 1.000 | 25,808 | 0 |
| chr16 | 145,067 | 139,660 | 0 | 5,407 | 0.963 | 32,483 | 5,407 |
| chr17 | 136,460 | 135,289 | 0 | 1,171 | 0.991 | 23,159 | 1,171 |
| chr18 | 127,423 | 126,786 | 0 | 637 | 0.995 | 24,396 | 637 |

| | | | | | | | |
|---|---|---|---|---|---|---|---|
| chr19 | 114,997 | 114,573 | 0 | 424 | 0.996 | 21,678 | 424 |
| chr20 | 108,334 | 108,067 | 0 | 267 | 0.998 | 19,765 | 267 |
| chr21 | 66,130 | 66,130 | 0 | 0 | 1.000 | 13,356 | 0 |
| chr22 | 67,949 | 66,404 | 2 | 1,543 | 0.977 | 16,642 | 1,543 |

### Supplementary Algorithm 1: Sketch of Chromosome-Scale Phasing Algorithm at Informative Markers

Notation

Genotype g at a SNP = number of copies of PLINK allele 2 (0, 1 or 2; NA = missing).

A1, A2 = the SNP’s PLINK allele 1 and allele 2 (nucleotides).

“Het” = genotype 1; “hom” = genotype 0 or 2.

Each parent P has two haplotypes, P_1 and P_2. Each child C has C.Pat (allele from the father) and C.Mat (allele from the mother).

1. For each family (families can be processed in parallel)

   1.1 Order the family’s columns as father, mother, children. Skip the family if a parent is not genotyped or if it has fewer than three children.

   1.2 Select informative SNPs: SNPs with no missing genotype in the family, exactly one parent het and the other hom, and every child’s genotype among those possible from the parents’ genotypes (Mendelian consistent). Skip the family if there are none.

   1.3 Determine the allele each parent passed on at the informative SNPs.

   For parent P, at SNPs where P is het (the other parent O is hom): copies of A2 from P = g(child) - g(O)/2, so the child received A1 (0 copies) or A2 (1 copy) from P.

   At SNPs where P is hom (O is het): every child received P’s only allele (marked “hom”).

   Result: for each parent, a SNP × child table of the allele that parent passed on, sorted by position.

   1.4 Children: C.Pat = allele from the father’s table; C.Mat = allele from the mother’s table.

   1.5 Parents, using crossovers (separately for father and mother):

      a. Choose a reference child: one with no crossover from this parent in the xoDetect() results if there is one, otherwise the first child.

      b. P_1 = the alleles the reference child received from P. If that child has crossovers, count at each SNP the crossovers before it (by crossover end position). Where the count is odd, the child carries P’s other haplotype, so switch to the other allele (except at hom SNPs).

      c. P_2 = the other allele at each SNP, except at SNPs where P is hom (P_2 = P_1).

   1.6 Combine 1.4 and 1.5 to give the phased table of informative SNPs.

   1.7 Phase the remaining (non-informative) SNPs one at a time, according to the parents’ genotypes. Throughout, a child whose genotype is missing or impossible for its parents is left unphased (NA).

Inherited haplotype of child C from parent P around the SNP: find the nearest phased SNP on each side where P_1 ≠ P_2 and C’s allele from P is known, and read whether C carries P_1 or P_2 there. If the two sides agree, that is the inherited haplotype (one side suffices at a chromosome end). If they disagree (a crossover lies between them), it is unknown.

a. A parent’s genotype is missing: leave the SNP unphased.

b. Both parents hom: each parent passes on its only allele. For children with the expected genotype, C.Pat = father’s allele and C.Mat = mother’s allele. P_1 = P_2 = P’s allele.

c. One parent het (H), one hom (O):

O_1 = O_2 = O’s allele.

For each child, allele from O = O’s allele; allele from H is derived from the child’s genotype, as in 1.3.

H’s phase: each child that received allele a from H and inherited H’s haplotype k implies H_k = a. If all such children imply the same phase, set H_1 and H_2; otherwise (no evidence, or conflicting evidence) leave H unphased.

d. Both parents het:

Hom children: C.Pat = C.Mat = their only allele.

Each parent P is phased from the hom children as in (c), using the haplotype each inherited from P; otherwise P is left unphased.

Het children: for each phased parent P, allele from P = P_k, where k is the haplotype the child inherited from P.

– If one parent’s allele is known, the other parent passed on the other allele.

– If both are known and different, use them.

– If both are known and equal (impossible for a het child), or neither is known, leave the child unphased.

1.8 Combine the informative and non-informative SNPs, sorted by chromosome and position.

2. Output

2.1 Drop families that could not be phased, with a message.

2.2 Build one VCF object:

Rows = all SNPs, in genomic order, with chromosomes in UCSC style (e.g. chr4).

REF/ALT = PLINK allele 2 / allele 1.

Columns = family members, in FAM file order; colData = family ID, father, mother, sex and affected status from the FAM file.

GT = for each haplotype allele, 0 if REF, 1 if ALT, “.” if unphased; children are written “Pat|Mat” and parents “_1|_2”.

2.3 Return the VCF object (it can be written to a file with writeVcf()).
